# Exposure to BPA and/or PFOA disrupts human intestinal organoid homeostasis: focus on the protective capacity of a probiotic formulation

**DOI:** 10.64898/2026.12.11.773188

**Authors:** C. Giommi, M. Lombó, C. Santoni, E. Giorgini, M. Diaz, J. Taelman, J. Guiu, O. Carnevali

## Abstract

**Background:** Bisphenol A (BPA) and perfluorooctanoic acid (PFOA) are widespread environmental contaminants that may affect intestinal homeostasis, yet their effects on the human intestinal epithelium, particularly under combined exposure, remain poorly characterized. Here, we investigated the effects of BPA and PFOA, alone and in combination, in a human intestinal organoid model and evaluated the potential protective effects of the probiotic formulation SLAB51.

**Methods:** Human intestinal organoids derived from non-pathological tissue were exposed to BPA and/or PFOA over a broad concentration range, with or without probiotic co-administration. Organoid morphometry and viability were assessed together with intestinal cell-type markers, proliferation, lipid alterations, and DNA damage and repair. An integrated morphometric, molecular, immunostaining and Fourier-transform infrared (FTIRI) spectroscopy approach was used to characterize the biological responses.

**Results:** The exposure to BPA and PFOA singularly reduced organoid area over a broad concentration range, with non-monotonic responses that were not consistently associated with reduced viability or changes in the organoid composition in terms of the major intestinal cell populations. Ki-67 did not show significant alterations, suggesting that impaired proliferation alone does not account for the morphological changes. Both contaminants, individually and in combination, were associated with increased lipid peroxidation and lipid saturation. Furthermore, BPA and/or PFOA increased TUNEL-positive cells and PARP1 levels, indicating enhanced DNA damage and activation of DNA damage-response pathways. Probiotic administration attenuated several of these alterations, including contaminants-induced changes in organoid area, lipid homeostasis and DNA fragmentation.

**Conclusions:** These findings demonstrate that BPA and PFOA, both alone or in combination, can disrupt multiple aspects of human intestinal epithelial homeostasis in a physiologically relevant human 3D model, including morphometry, lipid homeostasis and genomic stability. The results further provide initial evidence that probiotic co-administration may protect against contaminant-induced intestinal toxicity. Human intestinal organoids may therefore represent a valuable platform for investigating environmental exposures toxicity and potential microbiota-based strategies against these effects.

## 1. Introduction

The intestinal epithelium is a major interface between the human body and the external environment and plays a central role in nutrient absorption, barrier function, and tissue homeostasis. Its continuous exposure to environmental contaminants makes the intestine an important target for the biological effects of endocrine-disrupting chemicals (EDCs). Among these, bisphenol A (BPA) and perfluorooctanoic acid (PFOA) are widespread environmental contaminants that have been associated with intestinal structural and functional alterations in several experimental models. BPA exposure has been shown to increase intestinal permeability and disrupt epithelial barrier integrity, while also inducing oxidative stress, inflammation, and cellular damage [1,2]. BPA has also been associated with mitochondrial dysfunction in intestinal goblet cells, providing evidence for disturbances in epithelial oxidative homeostasis [3]. Similarly, PFOA exposure has been associated with alterations in intestinal tight-junction gene expression and barrier integrity in mouse intestine [4,5], while recent *in vitro* studies have further demonstrated PFOA-induced oxidative stress, mitochondrial dysfunction, and impaired intestinal barrier function in Caco-2 cells [6] and in Caco-2/HT29-MTX co-cultures[7]. Both contaminants have recently been investigated in three-dimensional murine intestinal models. BPA exposure has been reported to alter intestinal homeostasis, including organoid growth and epithelial cellular composition [8], whereas PFOA and PFOS exposure has been shown to affect intestinal organoid growth and fatty-acid absorption, further supporting the ability of PFAS to interfere with epithelial homeostasis in three-dimensional models [9]. Importantly, EDCs may exhibit non-monotonic dose-response relationships, meaning that biological effects do not necessarily increase proportionally with increasing exposure levels. This phenomenon has been extensively discussed for BPA and other EDCs and has important implications for toxicological evaluation and risk assessment [10–12]. A major limitation of the current evidence is that most studies have investigated individual contaminants, whereas humans are continuously exposed to complex mixtures of environmental chemicals. Combined exposure may elicit biological responses that differ from, or cannot be predicted solely from, those induced by individual compounds. Experimental studies of chemical mixtures have demonstrated that combined exposures can modify intestinal barrier function, microbiota composition, and inflammatory or metabolic responses, highlighting the importance of considering cumulative exposure in environmental toxicology [13,14]. In particular, combined exposure to BPA and diisobutyl phthalate (DIBP) has been associated with greater intestinal toxicity than individual exposure, including alterations in intestinal permeability and tissue homeostasis [13]. Considering other human models, the combination of BPA and PFOA was able to alter human fetal osteoblast spheroids mineralization and morphometry [15] while the combinatory exposure to Bisphenol S (BPS) and Perfluorooctanesulfonic acid (PFOS) impacted the growth, cortical and choroid plexus development and mitochondrial functionality in human brain organoids [16]. Even tough interactions among environmental contaminants have therefore been increasingly recognized as relevant determinants of intestinal toxicity, the effects of combined BPA and PFOA exposure on the human intestinal epithelium remain insufficiently characterized. Although epidemiological studies have investigated human exposure to BPA and PFOA, experimental evidence from human intestinal models remains comparatively limited. Existing in vitro studies have primarily focused on chemical transport across the intestinal epithelium and barrier integrity in monolayer cultures, while studies using murine three-dimensional intestinal organoids have explored effects on lipid absorption and cellular function. However, the effects of combined BPA and PFOA exposure on intestinal morphology, barrier integrity, lipid homeostasis, and genomic damage remain insufficiently characterized in human intestinal organoids. Intestinal organoids have emerged as physiologically relevant *in vitro* models that bridge conventional cell cultures and animal models for investigating human intestinal responses to environmental toxicants [17,18]. Derived from adult intestinal stem cells, they retain self-renewal capacity and generate diverse epithelial cell populations, recapitulating key features of intestinal organization and function [19]. Their cellular heterogeneity and long-term stability make them particularly suitable for assessing the effects of individual and combined contaminant exposures. The intestinal microbiota may also influence host responses to environmental toxicants, and probiotics have attracted increasing interest as potential modulators of contaminant-induced intestinal damage. Environmental contaminants, including bisphenols and PFAS, can alter gut microbial composition and metabolic activity, supporting the relevance of microbiota-mediated mechanisms in contaminant toxicity [14,20]. Our previous studies have shown that probiotic supplementation can mitigate BPA-associated toxicity *in vivo*. Specifically, SLAB51 attenuated BPA-induced reproductive toxicity in zebrafish [21], counteracted alterations in gut architecture and microbiota composition along the gut–liver–brain axis [22], and alleviated BPA-induced disturbances in hepatic lipid and carbohydrate metabolism [23]. Similarly, *Bacillus subtilis* var. *natto* mitigated PFOA-induced alterations in zebrafish ossification and development [24]. These findings provide a rationale for investigating probiotics as potential modulators of contaminant-induced human intestinal toxicity. However, evidence for probiotic-mediated protection and mitigation against combined potential EDC exposure in advanced human intestinal models remains limited. In this study, we investigated the effects of BPA and PFOA at concentrations relevant for human consumption, alone and/or in combination, on human intestinal organoids and evaluated the potential protective effects of the selected probiotic formulation. An integrated morphometric, molecular, immunostaining, and FTIRI-based approach was used to characterize alterations in organoid morphology and viability, epithelial composition, proliferation, lipid homeostasis, and DNA damage.

## 2. Materials and methods

### 2.1 Human Intestinal Organoids Derivatization

Ileal tissue samples from three healthy donors were obtained through the Biobank HUB-ICO-IDIBELL, supported by the Instituto de Salud Carlos III (PT20/00171) and the Xarxa de Bancs de Tumors de Catalunya (XBTC), funded by the Pla Director d’Oncologia de Catalunya. Human intestinal organoids were obtained following the protocol described by Pleguezuelos-Manzano and collegues in 2020 [25]. Human intestinal organoids were subsequently cultured using IntestiCult Organoid Growth Medium (STEMCELL Technologies) supplemented with 10% penicillin/streptomycin and Matrigel growth factor reduced (Corning, New York, USA) in a 48-well flat bottom plate incubated at 37°C and 5% of CO_2._

### 2.2 Human Intestinal Organoids Exposure to BPA and/or PFOA and Concomitant Probiotic Administration

BPA and PFOA concentrations as well as suitable probiotic concentration selection are reported in supplementary materials and methods. During organoids seeding, probiotic was administered through Matrigel by mixing organoids with lyophilized probiotic resuspended in 3 µL ultra-pure water and by adding in the medium the same concentration of probiotic resuspended in 3 µL ultra-pure water. The treatment lasted 4 days in total with probiotic treatments starting at seeding while BPA and/or PFOA exposure starting one day after seeding to let the organoids form and then lasting for 3 days. To preserve bacteria vitality, the penicillin/streptomycin supplementation in the medium was avoided. The experimental design was set up as indicated in Table 1.

**Table 1.**
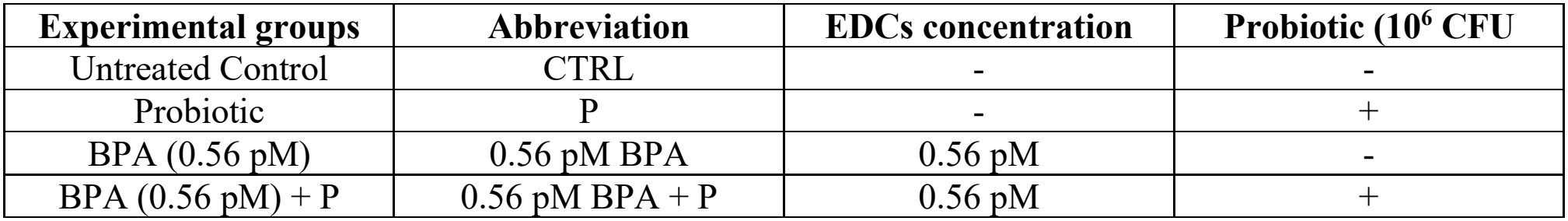
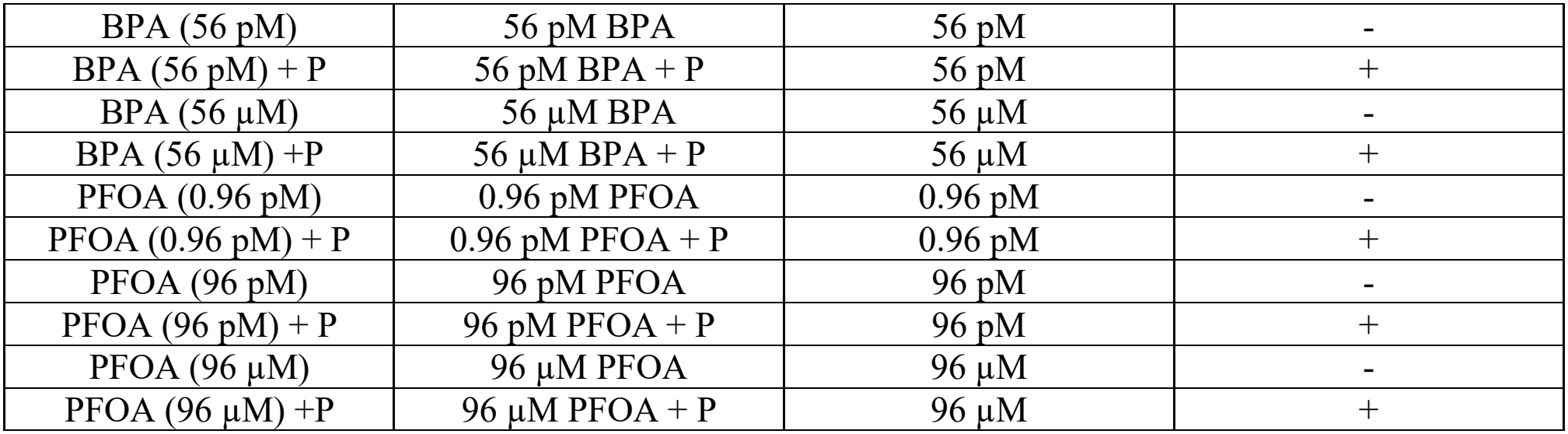
Experimental design showing the treatment conditions applied to each experimental group.

| **Experimental groups** | **Abbreviation** | **EDCs concentration** | **Probiotic (10<sup>6</sup> CFU** |
|---|---|---|---|
| Untreated Control | CTRL | - | - |
| Probiotic | P | - | + |
| BPA (0.56 pM) | 0.56 pM BPA | 0.56 pM | - |
| BPA (0.56 pM) + P | 0.56 pM BPA + P | 0.56 pM | + |
| BPA (56 pM) | 56 pM BPA | 56 pM | - |
| BPA (56 pM) + P | 56 pM BPA + P | 56 pM | + |
| BPA (56 µM) | 56 µM BPA | 56 µM | - |
| BPA (56 µM) +P | 56 µM BPA + P | 56 µM | + |
| PFOA (0.96 pM) | 0.96 pM PFOA | 0.96 pM | - |
| PFOA (0.96 pM) + P | 0.96 pM PFOA + P | 0.96 pM | + |
| PFOA (96 pM) | 96 pM PFOA | 96 pM | - |
| PFOA (96 pM) + P | 96 pM PFOA + P | 96 pM | + |
| PFOA (96 µM) | 96 µM PFOA | 96 µM | - |
| PFOA (96 µM) +P | 96 µM PFOA + P | 96 µM | + |

Based on the results obtained during the above mentioned experiment, the same experimental design was then repeated considering 56 pM BPA and 96 pM PFOA and including the group co-exposed to 56 pM BPA and 96 pM PFOA (BPA+PFOA) and the BPA+PFOA+P group. The experimental design was set up as indicated in Table 2.

**Table 2.** Experimental design showing the treatment conditions applied to each experimental group.

| **Experimental groups** | **Abbreviation** | **EDCs concentration** | **Probiotic (10<sup>6</sup> CFU** |
|---|---|---|---|
| Untreated Control | CTRL | - | - |
| Probiotic | P | - | + |
| BPA (56 pM) | BPA | 56 pM | - |
| BPA (56 pM) + P | BPA + P | 56 pM | + |
| PFOA (96 pM) | PFOA | 96 pM | - |
| PFOA (96 pM) + P | PFOA + P | 96 pM | + |
| BPA (56 pM) + PFOA (96 pM) | BPA + PFOA | 56 pM BPA + 96 pM PFOA | - |
| BPA (56 pM) + PFOA (96 pM) + P | BPA + PFOA + P | 56 pM BPA + 96 pM PFOA | + |

DMSO (0.02%) and ultra-pure water (3 µL) were used as vehicles for EDCs and the probiotic, respectively, and were maintained at constant concentrations/volumes across all experimental groups throughout the experimental period. The whole experiment was conducted on at least 300 organoids per group obtained from three different organoids lines derived from three different patients in order to include possible individual sensitivity. For organoids area measurement, RT-qPCR and FTIRI analysis, three biological replicates were included, consisting of organoids derived from three different patients, in order to account for inter-individual biological variability. Following the identification of the patient-derived organoid line showing the greatest response to the treatments, immunostaining and TUNEL assays were further performed on this selected line. These analyses were conducted using organoids obtained from different passages and independently subjected to the treatment protocol, allowing the reproducibility of the observed treatment effects to be assessed within the selected patient-derived organoid model. Samples from all the three different organoids lines were microphotographed at day 4 after seeding using a ZEISS Axio Observer microscope at 5 X magnification mounted in an incubator chamber at 37 °C and 5% of CO_2_ for the measurement of organoids area which were computed using Fiji ImageJ Software. Organoids for FTIRI and whole-mount immunostaining were collected and centrifuged at 100 x g for 5 minutes at 4 °C. Supernatant was removed and then organoids were fixed in immunofix (Bio-Optica, Milan, Italy) for 1 hour. Organoids were then washed 3 times in deionized water and then stored in deionized water until employed.

### 2.3 Viability of Human Intestinal Organoid Exposed to different BPA or PFOA Concentrations

In order to evaluate the possible impact of different concentration of BPA or PFOA on human intestinal organoids viability, the PrestoBlue™ Cell Viability Reagent (Thermo Fisher Scientific, Barcelona, Spain) was used on the three organoids lines according to manufacturer’s instructions.

### 2.4 Transcript Analysis of Human Intestinal Organoid Exposed to different BPA or PFOA Concentrations

For each of the three human intestinal organoids lines and for each experimental group, total RNA was extracted from human intestinal organoids using the RNeasy Micro Kit (QIAGEN, Barcelona, Spain) according to the manufacturer’s instructions. The RNA final concentrations and 260/230 and 260/280 ratios were determined with the NanoDrop 1000 Spectrophotometer (Thermo Fisher Scientific, Waltham, USA). Before use, the total RNA was treated with DNase to remove genomic DNA (1 μl DNAse I and 1 μl of Reaction Buffer 10X at 37 °C for 10 minutes, Sigma-Aldrich, St. Louis, USA). Subsequently, 1 μg of total RNA was used for cDNA synthesis with the Transcriptor First Strand cDNA Synthesis Kit (Roche, Basel, Swiss). real-time PCRs (RT-qPCRs) were performed using PowerUP SYBR Green Master Mix (Applied Biosystems, California, USA) on a LightCycler 480 machine (Roche Diagnostics, Barcelona, Spain). All samples were analyzed in duplicate with a final quantity of 100 ng of cDNA template per each reaction. All RT-qPCR reactions were carried out using a primer annealing temperature of 60 °C. Fluorescence was monitored at the end of each cycle. The mRNAs of the housekeeping genes Glyceraldehyde-3-phosphate dehydrogenase (*GAPDH*) and TATA-box binding protein (*TBP*) were used as internal standards in each sample in each run. For gene names and primers forward and reverse sequences, see Table 3.

**Table 3.**
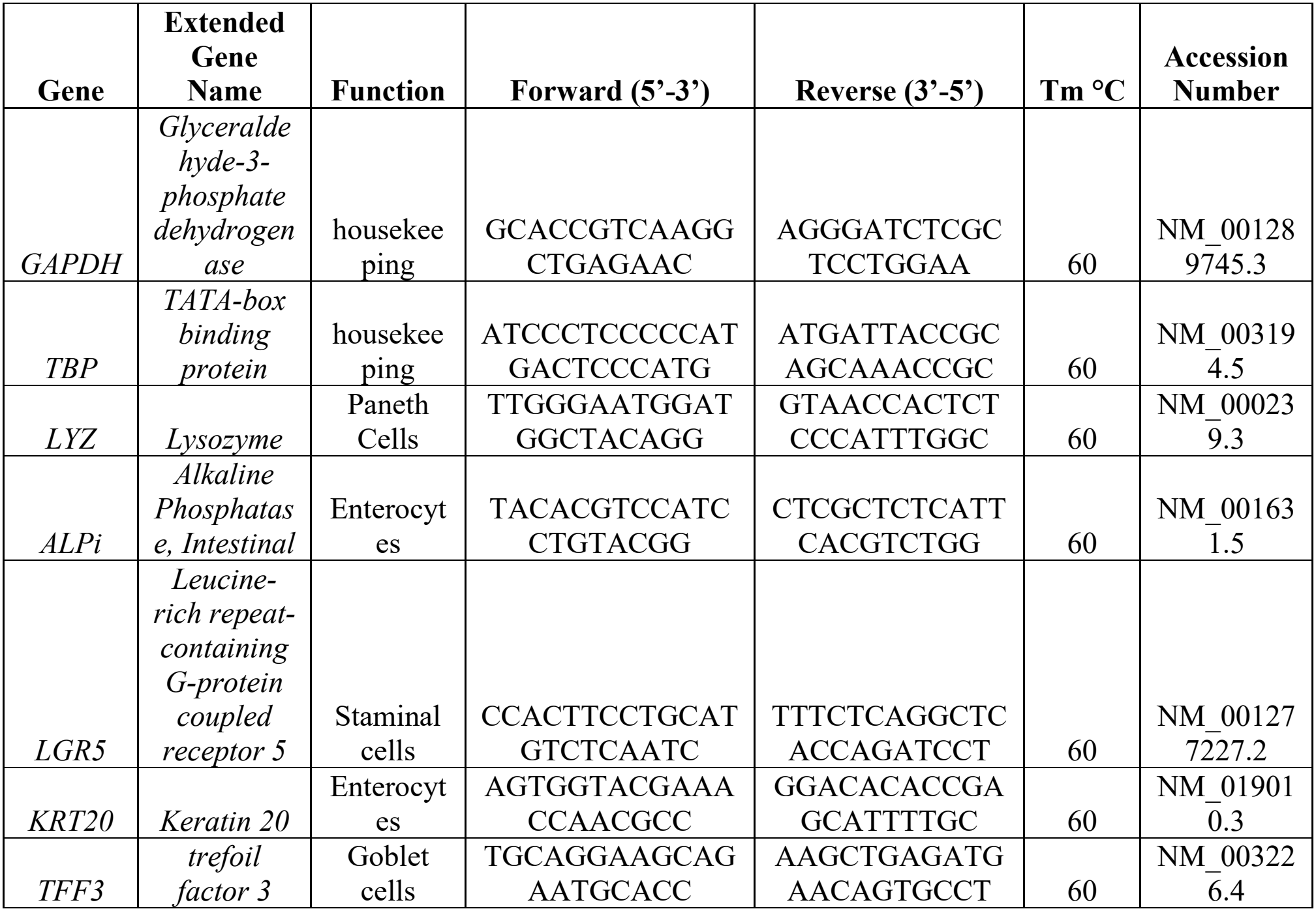
Gene names, functions, primers sequences, Tm °C and accession number for RT-qPCR.

Furthermore, the calculation of mRNA levels of target genes analyzed was performed using the 2-ΔCt method using the geometric mean of the two reference genes.

### 2.5 Fourier-Transformed Infrared (FTIRI) Spectroscopy of Human Intestinal Organoids exposed to BPA and/or PFOA and treated with Probiotic

Measurements were carried out by an INVENIO-R interferometer equipped with a Hyperion 3000 Vis-IR microscope and a Focal Plane Array (FPA) detector operating at liquid nitrogen temperature (Bruker Optics, Ettlingen, Germany). *n* = 3 organoids, were collected from each experimental group (CTRL, P, BPA, BPA+P, PFOA, PFOA+P, BPA+PFOA, BPA+PFOA+P) from each of the three human intestinal organoids lines, and deposited onto CaF2 optical windows (13 mm diameter, 1 mm thickness), transparent to the infrared radiation. Samples were left to air dry for 30 min before IR measurements. On each sample, the microphotograph and the corresponding IR image were acquired on an area of 164x164 µm^2^ by using a 15x condenser objective. IR images acquisitions were performed in transmission mode in the 4000-900 cm^−1^ spectral range (spectral resolution 4 cm^−1^). Each IR image consisted of 4096 pixels/spectra, with a spatial resolution of 2.56 x 2.56 µm^2^/pixel; each pixel/spectrum was the result of 128 scans. Before proceeding with the analysis of each sample, the background spectrum was acquired on a clean region of the CaF2 optical window, using the same setup (OPUS 7.5 software package, Bruker Optics, Ettlingen, Germany). All IR images were opportunely processed to correct artifacts due to the presence of atmospheric carbon dioxide and water vapor, and differences in thickness (respectively Atmospheric Compensation and Vector Normalization routines; OPUS 7.5 software package, Bruker Optics, Ettlingen, Germany). From each experimental group ∼300 spectra were extracted and submitted to Principal Component Analysis (PCA) in absorbance mode in the 1480-900 cm^-1^ range, upon vector normalization and two points baseline correction (Origin Pro software). The pre-processed IR spectra obtained as above described were also integrated under specific spectral ranges (Integration routine, B mode; OPUS 7.5 software package, Bruker Optics, Ettlingen, Germany). The integrated areas (A) were used to calculate the following band area ratios: ALIP/ATOT (ratio between the area of the 3050-2800 cm^-1^ range, describing the absorbance of alkyl moieties in lipid chains, named LIP, and the sum of the areas of the 3050-2800 cm^-1^ and 1780-900 cm^-1^ ranges, representative of the total absorbance, named TOT), and ACO/AAI (ratio between the area of the band at ∼1742 cm^-1^, describing the absorbance of C=O groups in lipid chains, named CO, and the area of the 1715-1600 cm^-1^ range, corresponding to Amide I band of proteins, named AI). Finally, pre-processed IR spectra were averaged in the whole range of acquisition to obtain for each experimental group the representative mean spectrum and the corresponding standard deviation spectra, which were curve fitted in the 3050-2800 cm^-1^ and 1360-900 cm^-1^ intervals. The number and position of the underlying bands were defined by the analysis of second derivative spectra and fixed during the curve fitting procedure; a Gaussian distribution was adopted for peak shape (GRAMS/AI 9.1, Galactic Industries, Inc., Salem, New Hampshire). For each identified peak, the integrated area (A) was used to calculate the following spectral parameters: ACH/ACH3 (ratio between the areas of areas of the peaks at ∼3010 cm^-1^ and ∼2958 cm^-1^); A968/A1242 (ratio between the areas of the peaks at ∼968 cm^-1^ and ∼1242 cm^-1^), and A991/A1242 (ratio between the areas of the bands at ∼991 cm^-1^ and ∼1242 cm^-1^).

### 2.6 Determination of DNA integrity with TUNEL assay of Human Intestinal Organoids Exposed to BPA and/or PFOA and Concomitant Administration of Probiotic

Fixed Organoids from different passages one line and independently subjected to the treatment protocol and from each experimental group were washed and permeabilized in PBS containing 10% BSA and 0.2% Triton X-100 for 1 h at 4 °C under orbital agitation. For the positive control (CTRL+), samples were treated with DNase I (final concentration: 0.65 U/µL) for 1 h at room temperature, followed by washing. TUNEL staining was performed using the TUNEL reaction mixture (Roche, Basel, Switzerland) for 2 h at 37 °C. Negative controls (CTRL−) were incubated with labelling solution lacking terminal deoxynucleotidyl transferase (TdT). After washing, nuclei were counterstained with DAPI (6.25 ng/mL) for 15 min at room temperature. Samples were mounted in a solution containing 60% glycerol, 40% PBS, 0.2% BSA, 0.2% Triton X-100, and 2.5 M fructose. Images of at least 10 organoids per group were acquired using a Nikon A1R confocal microscope, and TUNEL-positive cells were quantified using Fiji/ImageJ.

### 2.7 Whole Mount Immunostaining of Human Intestinal Organoids Exposed to BPA and/or PFOA and Concomitant Administration of Probiotic

Fixed Organoids from different passages one line and independently subjected to the treatment protocol and from each experimental group were washed three times with the same washing solution used for TUNEL assay and subsequently permeabilized in the same solution for 1 h at 4 °C under orbital agitation.

#### Ki-67 immunostaining

For Ki-67 immunostaining, organoids were incubated overnight at 4 °C with mouse monoclonal anti-Ki-67 antibody (1:200; Cell Signaling Technology, #9449). Negative controls (CTRL−) were processed without primary antibodies.

#### PARP-1 immunostaining

Organoids were incubated overnight at 4 °C with rabbit monoclonal anti-PARP-1 antibody (1:100; Abcam, #ab32138). Negative controls (CTRL−) were processed without primary antibodies.

#### γH2AX and 53BP1 immunostaining

To assess DNA damage and repair foci, organoids were subjected to DNA denaturation by incubation in deionized water for three washes of three minutes each, followed by treatment with 2 M HCl for 2 h at 20 °C. Residual acid was removed by three additional washes of three minutes each with deionized water. Samples were then equilibrated in washing solution for 1 h at 4 °C and incubated overnight at 4 °C with mouse monoclonal anti-53BP1 (1:100; Abcam, ab175933) and rabbit monoclonal anti-γH2AX (1:100; Abcam, ab26350). Negative controls were processed without primary antibodies.

#### Secondary antibody incubation and counterstaining

Following primary antibody incubation, samples were washed four times for 15 min in washing solution and subsequently incubated in the same solution for 1 h at 4 °C. For Ki-67 staining, Alexa Fluor 647-conjugated goat anti-mouse IgG (1:400; Invitrogen) was used. For PARP-1 Alexa Fluor 488-conjugated goat anti-rabbit IgG (both 1:400; Invitrogen) was used. For γH2AX/53BP1 stainings, Alexa Fluor 647-conjugated goat anti-mouse IgG and Alexa Fluor 488-conjugated goat anti-rabbit IgG (both 1:400; Invitrogen) were used. DAPI (6.25 ng/mL) was added for nuclear counterstaining, and Alexa Fluor 568-conjugated phalloidin (1:400; Invitrogen) was used to visualize the actin cytoskeleton in Ki-67 immunostainings. After incubation, samples were washed twice for 20 min in washing solution and resuspended in mounting medium as for TUNEL analysis.

Immunofluorescence images were acquired using a Nikon A1R confocal laser scanning microscope. Image analysis and quantification of Ki-67-positive cells, PARP-1-positive cells and DNA damage/repair foci were performed using Fiji/ImageJ software.

### 2.8 Statistical Analysis

Statistical analyses were performed using Graphpad V8.0.1 (GraphPad Software, Inc., San Diego, CA, USA). When the collected data was expressed in percentage, arcsin transformation was conducted before further analysis. The normality of the data was checked using Shapiro–Wilk test (*P* > 0.05). Outliers identification was performed and the identified outliers were removed. Differences between CTRL and treatment groups were analyzed using one-way ANOVA for parametric data, whereas, for non-parametric data, a Kruskal–Wallis test was applied. Values of *P* < 0.05 were considered statistically significant.

## 3. Results

### 3.1 Impact of BPA or PFOA on Human Intestinal Organoids Viability

PrestoBlue assay does not identify any changes in the viability comparing organoids untreated (NTC) and treated with 0.02% of DMSO as vehicle (Supplementary Figure 1a), thus 0.02% DMSO control group was used for further comparisons with BPA and PFOA exposed groups. The exposure to the different concentrations of BPA tested does not affect the viability of the organoids, despite only a trend in decrease was present considering 0.56 and 56 µM concentrations (Supplementary Figure 1b). Regarding PFOA exposure, none of the tested concentration resulted in a viability decrease (Supplementary Figure 1c).

### 3.2 BPA or PFOA Exposure Alter Human Intestinal Organoids Area

Regarding BPA exposure, among the concentrations tested, 0.56 pM, 56 pM and 56 µM concentrations significantly decreased organoids area (Supplementary Figure 2a) compared to 0.02% DMSO. Considering PFOA, the exposure to 0.96 pM, 96 pM, 0.96 µM and 96 µM decreased the organoids area compared to 0.02% DMSO (Supplementary Figure 2b).

### 3.3 BPA or PFOA Exposure Do Not Affect Expression Levels of Marker of the Different Intestinal Cell Lineages

Gene expression of *LGR5*, *KRT20*, *ALPi*, *TFF3* and *LYZ1* were determined using RT-qPCR under different BPA or PFOA concentrations (Supplementary Figure 3). Regarding BPA exposure, only an increase of *ALPi* transcript level was found in 56 µM compared to CTRL (Supplementary Figure 3d), while the expression of the other genes was not affected. As for PFOA, the expression of these genes was not affected by none of the concentrations tested.

### 3.4 Probiotic Administration and Human Intestinal Organoids Area

Considering probiotic administration through the Matrigel, none of the concentrations tested affected organoid morphometry (Supplementary Figure 4a). The administration of probiotic at the concentration of 10^7^ CFU in the medium decreased the area of organoids while all the other concentrations did not induce changes respect to CTRL group (Supplementary Figure 4b). Thus, 10^6^ CFU could represent a suitable concentration for further investigation since it is the highest concentration that does not interfere with organoids culture. A subsequent experiment to assess the use of probiotic administration at 10^6^ CFU concomitantly in Matrigel and in medium was conducted and results did not show any significant differences compared to CTRL (Supplementary Figure 4c), showing that probiotic can be administered up to 10^6^ CFU to intestinal organoids without affecting their area.

### 3.5 Effects of Individual and Combined BPA and PFOA exposure on Human Intestinal Organoids Area and the protective potential of Probiotic administration

Based on the evidence from the previous results, the protective capacity of 10^6^ CFU probiotic against BPA- and PFOA-induced morphometrical alterations in human intestinal organoids was assessed. Results obtained clearly evidenced the ability of the probiotic to protect from the reduction of organoids area induced by 56 pM BPA (Figure 1a). Considering PFOA, the probiotic administration completely protected against the organoid area reduction induced by the 96 pM PFOA, while considering the exposure to 0.96 pM a partial protection was evident, being 0.96 pM+P not significant both to CTRL and 0.96 pM alone (Figure 1b). As for the effects of the exposure to 56 pM BPA together with 96 pM PFOA, a significant decrease of organoids area compared to CTRL was observed, an alteration that was not evident in the group co-administered with probiotic (Figure 1c).

**Figure 1.**
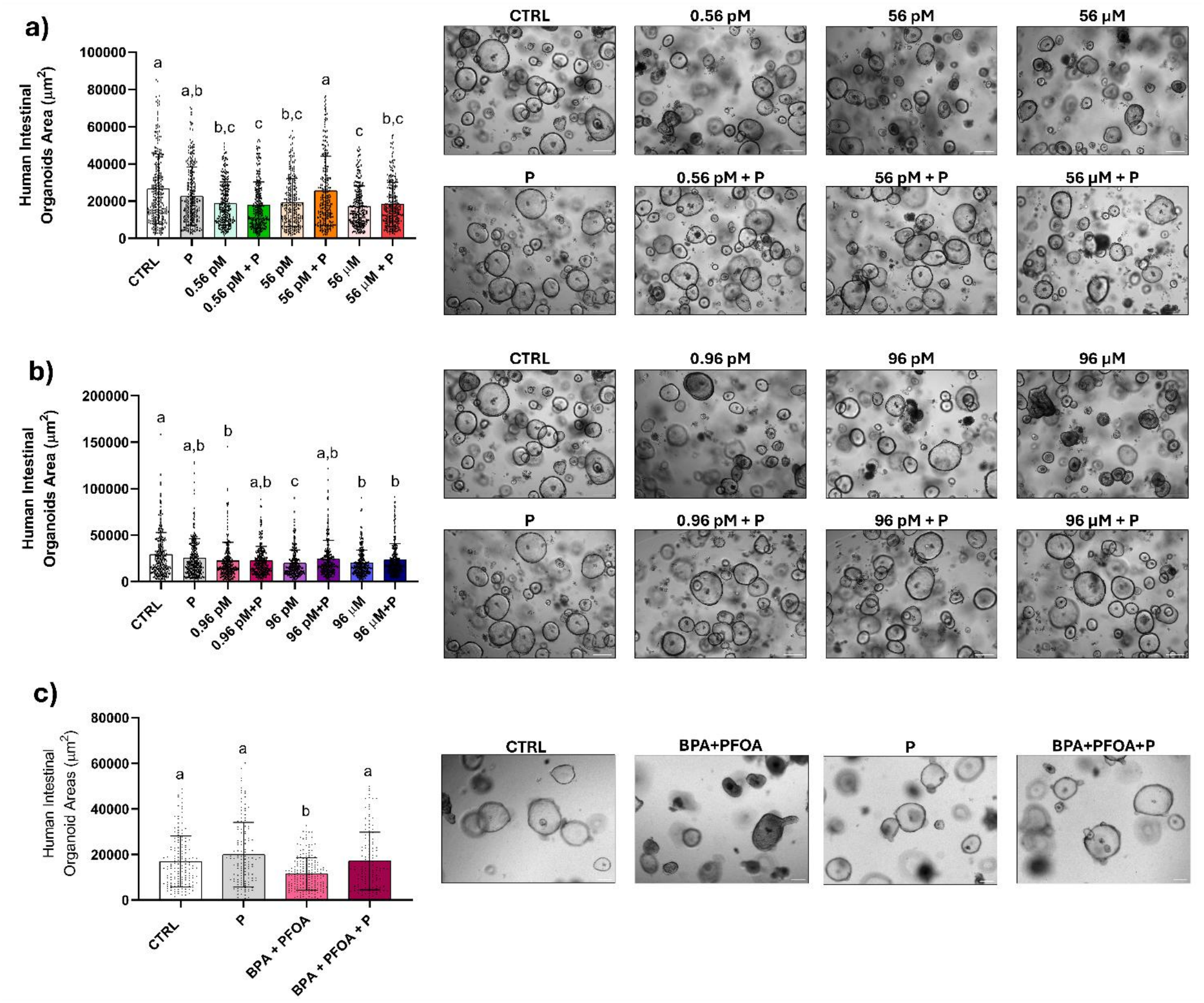
Morphometric analysis of human intestinal organoids. Organoids area measurements in (a) BPA and probiotic co-treated groups, (b) PFOA and probiotic co-treated groups, and (c) BPA + PFOA and probiotic co-treated groups. Data are presented as mean ± SD (n = 200). Letter “a” was assigned to the group having the highest value. Groups sharing the same letters are not significantly different, while groups with different letters are significantly different (*P* < 0.05). Groups labeled with two letters are not significantly different from other groups carrying either letter. Representative micrographs for each experimental group are shown; scale bar = 200 µm.

### 3.6 BPA and/or PFOA do not affect the level of Ki-67 proliferation marker in human intestinal organoids

Considering the quantification of the nuclear marker of proliferation Ki-67, none of the contaminants alone or in mixture were able to induce an alteration in the level of this marker both compared to CTRL and P groups despite a trend in decrease was present (Figure 2a). Interestingly, only an increase of Ki-67 levels was observed in BPA+P compared to BPA and in BPA+PFOA+P compared to BPA+PFOA, while no differences were observed comparing PFOA+P with PFOA (Figure 2a). Representative microphotographs of Ki-67 whole mount immunostaining are shown in Figure 2b.

**Figure 2.**
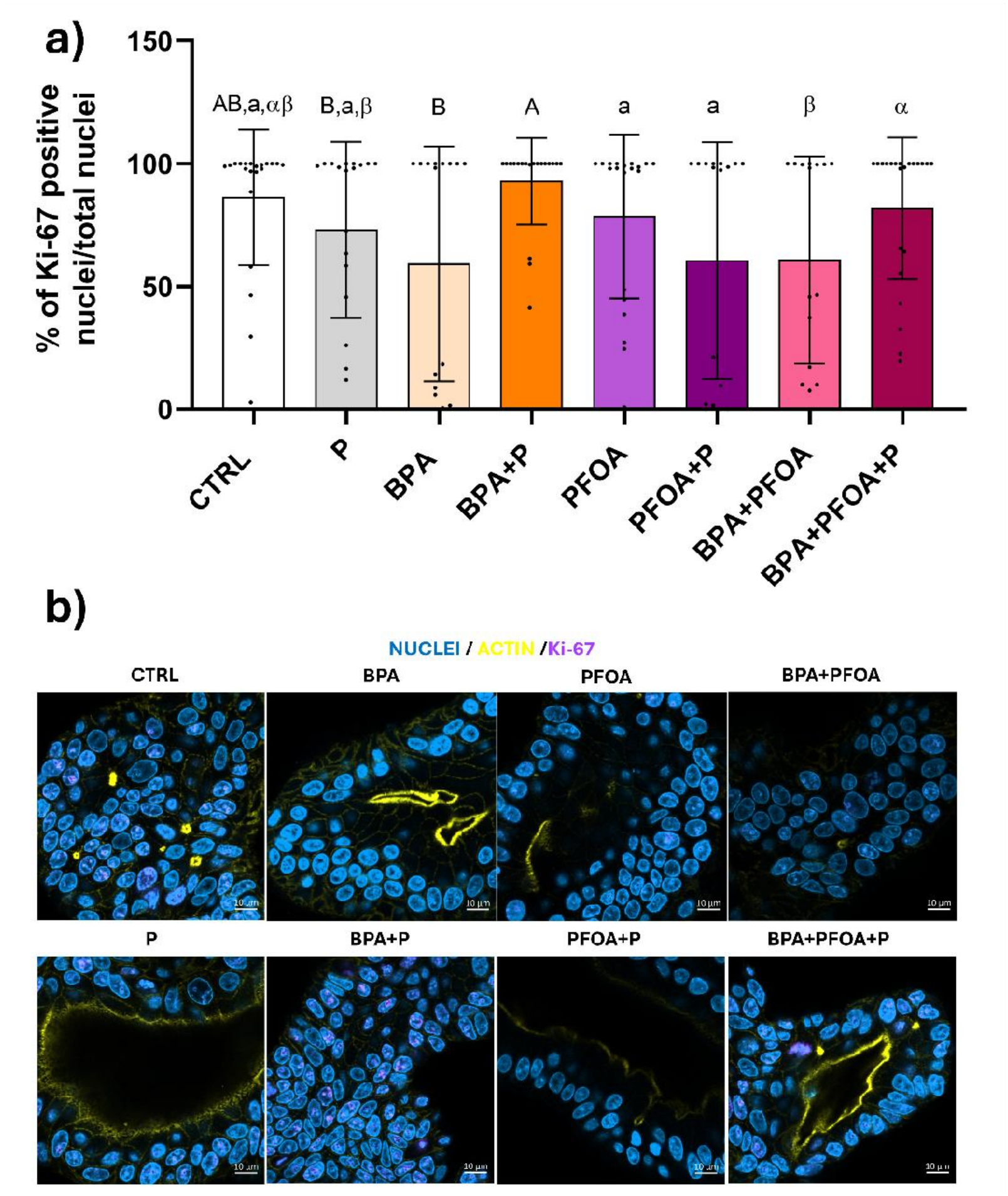
Analysis of human intestinal organoids proliferation. (a) Ki-67 staining was analyzed in BPA and probiotic, PFOA and probiotic, and BPA + PFOA and probiotic co-exposures. Data are presented as mean ± SD (n per group: CTRL = 21; P and BPA + P = 19; BPA and BPA + PFOA = 16; PFOA = 20; PFOA + P = 17; BPA + PFOA + P = 22). Upper-case letters indicate significant differences among CTRL, P, BPA, and BPA+P; lower-case letters indicate significant differences among CTRL, P, PFOA, and PFOA+P; Greek letters indicate significant differences among CTRL, P, BPA+PFOA, and BPA+PFOA+P. For each comparison, the letter “A”, “a”, or “α” was assigned to the group with the highest value. Groups sharing the same letter (upper-case, lower-case, or Greek) are not significantly different, whereas groups labeled with different letters are significantly different (*P* < 0.05). Groups labeled with two letters are not significantly different from groups carrying either of the two letters. (b) Representative organoids whole-mount immunostaining images showing nuclei in blue (DAPI), f-actin in yellow (phalloidin), and Ki-67 in purple; scale bar = 10 µm.

### 3.7 Impact of BPA and/or PFOA exposure on lipid saturation and peroxidation and the protective effect of Probiotic administration

FTIRI multivariate analysis (Figure 3a-c) revealed that both contaminants and even their combination possess a distinct phenotype compared to all the other experimental groups. In addition, data revealed that BPA+P, PFOA+P and BPA+PFOA+P groups were overlapped to the phenotype induced by P administration alone. Representative human intestinal organoid spectra is reported in Figure 3d. Regarding FTIRI univariate analysis, both contaminants, alone or in combination, were able to significantly increase lipid saturation and peroxidation, an effect that was not present in probiotic co-administration groups, despite only partially considering BPA+P being still significant both to CTRL and BPA groups alone for lipid saturation. Results are reported in Table 4.

**Figure 3.**
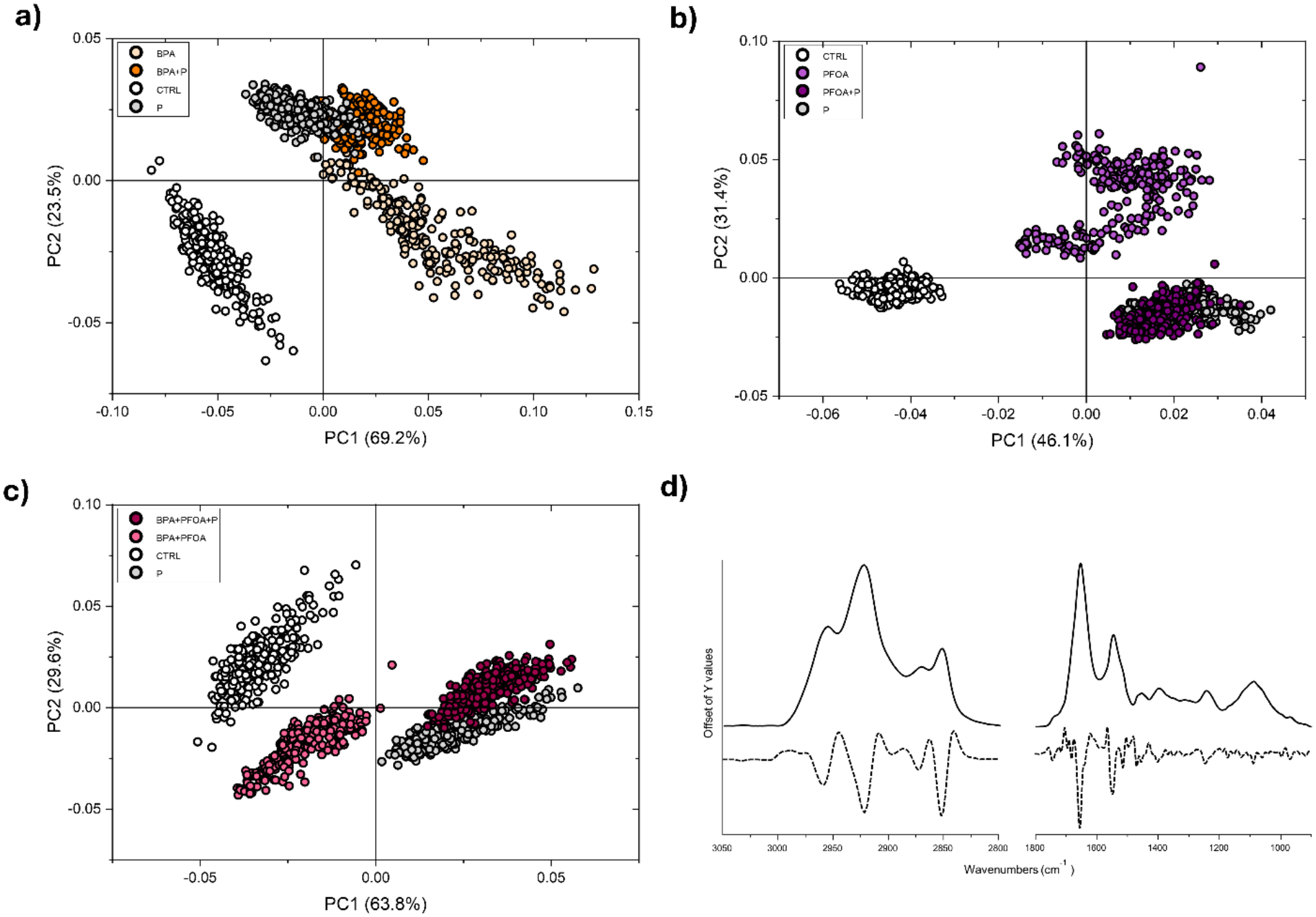
FTIRI analysis of human intestinal organoids. Multivariate analysis of IR spectra performed with PCA score plots for (a) BPA and probiotic co-exposure, (b) PFOA and probiotic co-exposure, and (c) BPA + PFOA and probiotic co-exposure in the 3050–2800 cm⁻¹ and 1800–1000 cm⁻¹ spectral regions (n = 300 spectra). (d) Average spectra of human intestinal organoid samples are shown for the 3050–2800 cm⁻¹ and 1800–1000 cm⁻¹ spectral ranges. Spectra are presented in absorbance mode (solid black lines) and first-derivative mode (dotted black lines).

**Table 4.** Statistical analysis of the following spectral parameters: A_CH_/A_CH3_ (relative amount of unsaturation in lipid alkyl chains) and A_CO_/A_AI_ (relative amount of lipid peroxidation). Data are presented as mean ± S.D. (one-way ANOVA and Tukey’s multiple comparison tests; *P* < 0.05). Upper-case letters indicate significant differences among CTRL, P, BPA, and BPA+P; lower-case letters indicate significant differences among CTRL, P, PFOA, and PFOA+P; Greek letters indicate significant differences among CTRL, P, BPA+PFOA, and BPA+PFOA+P. For each comparison, the letter “A”, “a”, or “α” was assigned to the group with the highest value. Groups sharing the same letter (upper-case, lower-case, or Greek) are not significantly different, whereas groups labeled with different letters are significantly different. Groups labeled with two letters are not significantly different from groups carrying either of the two letters.

| **Experimental groups** | **A<sub>CH</sub>/A<sub>CH3</sub>** | **A<sub>CO</sub>/A<sub>AI</sub>** |
|---|---|---|
| **CTRL** | 0.00618±0.00066<sup>C,b,β</sup> | 0.00080±0.00023<sup>B,b,β</sup> |
| **P** | 0.00752±0.00058<sup>BC,b,β</sup> | 0.00136±0.00006<sup>B,b,β</sup> |
| **BPA** | 0.01111±0.00109<sup>A</sup> | 0.00256±0.00024<sup>A</sup> |
| **BPA+P** | 0.00855±0.00073<sup>B</sup> | 0.00108±0.00052<sup>B</sup> |
| **PFOA** | 0.01040±0.00004<sup>a</sup> | 0.00376±0.00119<sup>a</sup> |
| **PFOA+P** | 0.00634±0.00634<sup>b</sup> | 0.00127±0.00127<sup>b</sup> |
| **BPA+PFOA** | 0.01016±0.00103<sup>α</sup> | 0.00422±0.00037<sup>α</sup> |
| **BPA+PFOA+P** | 0.00510±0.00103<sup>β</sup> | 0.00100±0.00018<sup>β</sup> |

### 3.8 BPA and/or PFOA exposure alter DNA integrity and Probiotic administration protective ability

DNA damage was investigated using TUNEL assay. This analysis revealed an increase of DNA damage upon exposure to both contaminants alone or in combination compared to the CTRL (Figure 4a). Probiotic co-administration resulted in the complete absence of this damage considering both contaminants singularly or in mixture. The co-administration of BPA and probiotic also decreased the level of TUNEL compared to the CTRL (Figure 4a). Representative microphotographs for TUNEL analysis are shown in Figure 4b for all groups, together with negative and positive control representatives images. As for double strand DNA damage repair, co-localization of γH2AX and53BP1 was detected and quantified. The analysis only revealed an increase of double strand DNA repair foci in the BPA+P group compared to CTRL, BPA and P group (Figure 4c). Representative microphotographs are reported in Figure 4d. Considering the mechanism for single strand DNA damage repair, PARP-1 levels were investigated. The analysis revealed no differences between CTRL and P groups while an increased level of PARP-1 in all groups exposed to contaminants and co-exposed to contaminants and probiotic was evident compared to CTRL except for PFOA+P which showed same levels as CTRL and P groups and a reduced level compared to PFOA alone (Figure 4e). Representative microphotographs are reported in Figure 4f.

**Figure 4.**
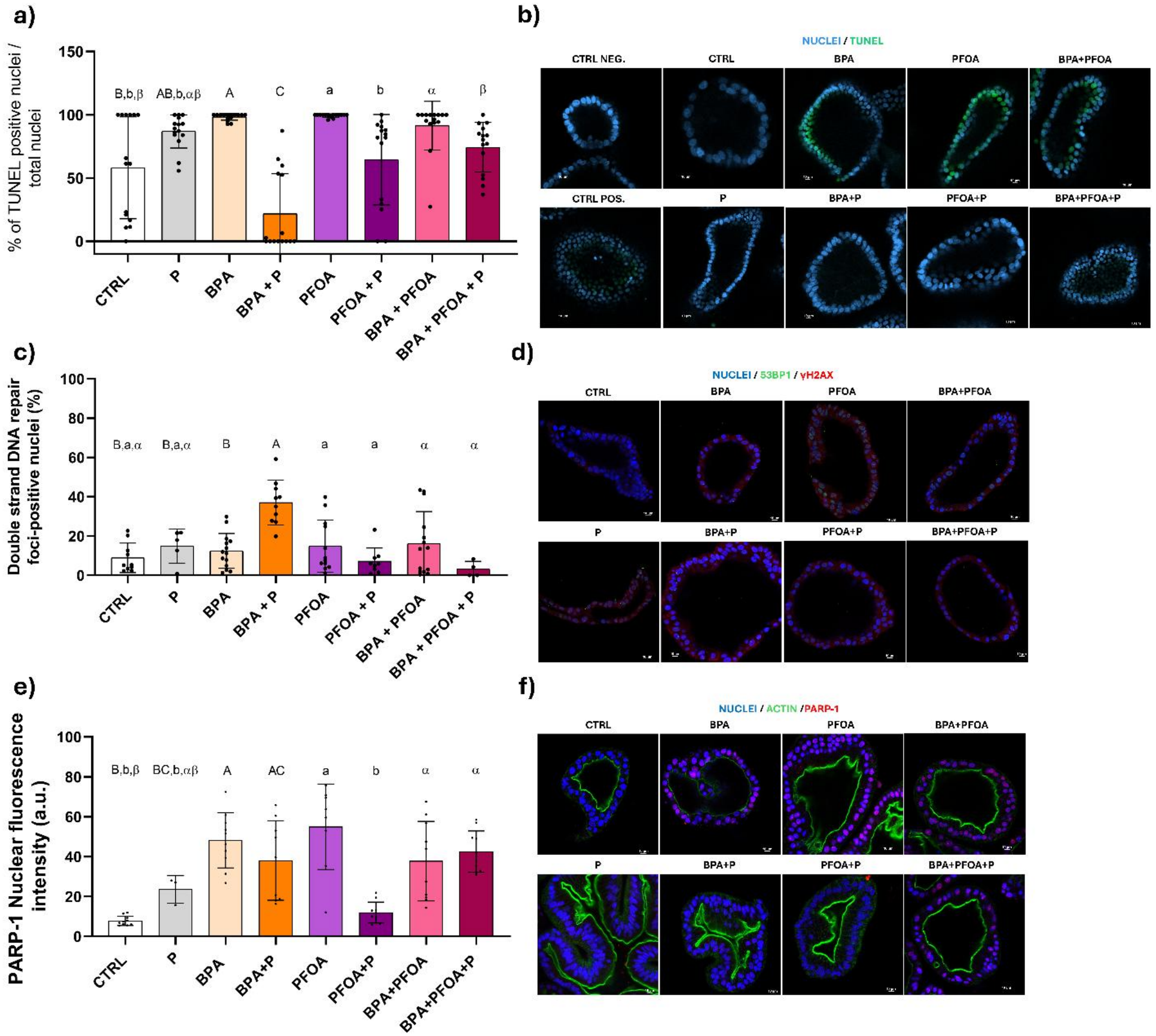
Analysis of DNA damage and repair in human intestinal organoids. (a) TUNEL assay for BPA and probiotic, PFOA and probiotic, and BPA + PFOA and probiotic co-exposures. Data are presented as mean ± SD (n = 14 for CTRL; n = 15 for all other groups). (b) Representative organoids micrograph showing nuclei in blue (DAPI) and TUNEL-positive nuclei in green. Negative and positive control representative images are also reported. Scale bar = 10 µm. (c) Double-strand DNA repair foci (53BP1 and γh2ax) were analyzed in BPA and probiotic, PFOA and probiotic, and BPA + PFOA and probiotic co-exposures. Data are presented as mean ± SD (n per group: CTRL, BPA + P, PFOA + P, BPA + PFOA, BPA + PFOA + P = 10; P = 5; BPA = 14; PFOA = 8). (d) Representative organoids whole-mount immunostaining images showing nuclei in blue (DAPI), 53BP1 in green, and γh2ax in red; scale bar = 10 µm. (e) PARP-1 single-strand DNA repair was assessed in BPA and probiotic, PFOA and probiotic, and BPA + PFOA and probiotic co-exposures. Data are presented as mean ± SD (n per group: CTRL and BPA = 10, BPA + P and PFOA + P = 9, BPA + PFOA = 14, BPA + PFOA + P = 4, P = 3, PFOA = 12). (f) Representative organoids whole-mount immunostaining images showing PARP-1 staining: nuclei in blue (DAPI), actin in green (phalloidin), and PARP-1 in red; scale bar = 10 µm. Upper-case letters indicate significant differences among CTRL, P, BPA, and BPA+P; lower-case letters indicate significant differences among CTRL, P, PFOA, and PFOA+P; Greek letters indicate significant differences among CTRL, P, BPA+PFOA, and BPA+PFOA+P. For each comparison, the letter “A”, “a”, or “α” was assigned to the group with the highest value. Groups sharing the same letter (upper-case, lower-case, or Greek) are not significantly different, whereas groups labeled with different letters are significantly different (*P* < 0.05). Groups labeled with two letters are not significantly different from groups carrying either of the two letters.

## 4. Discussion

This study was designed to evaluate the direct toxic effects of BPA, PFOA, and their combination on the human intestinal epithelium. To this end, an advanced human intestinal organoid model was employed as a physiologically relevant system capable of recapitulating key cell–cell interactions and features of the intestinal microenvironment. Unlike conventional immortalized human intestinal *in vitro* models, human intestinal organoids were derived from non-pathological tissue samples and retain the adult intestinal stem cell compartment, together with absorptive cell populations, thereby providing a more physiologically representative model of the intestinal epithelium. This approach was complemented by an integrated combination of morphometric, molecular, and immunostaining analyses to characterize the toxic effects of these EDCs and identify the biological processes and cellular pathways affected by their exposure. In parallel, the potential protective effects of the probiotic formulation SLAB51 were investigated by co-culturing human intestinal organoids with the probiotic bacteria. This experimental design enabled the assessment of both direct and indirect probiotic effects: direct effects were evaluated by incorporating the bacteria into the Matrigel matrix in which the organoids were grown, whereas indirect metabolic effects were investigated by adding the probiotic formulation to the culture medium.

Although the effects of individual environmental pollutants on intestinal architecture have been documented, their combined effects under more realistic exposure conditions remain poorly understood. BPA and PFOA have independently been shown to affect intestinal architecture in different experimental models [22,26,27], while recent evidence from human brain organoids has highlighted the potential developmental effects of combined BPS and PFOS exposure [16]. A recent study reported that three-day exposure to BPA (50–150 µM) reduced the surface area of murine intestinal organoids, with concentrations of 25–150 µM also affecting survival without altering overall cellular composition [8]. Consistently, our results showed reduced viability and area in human intestinal organoids exposed to 56 µM BPA. Notably, organoid area was also reduced at 0.56 and 56 pM, suggesting a non-monotonic dose–response relationship, which is well documented for BPA [28–31]. Similar to previous findings in murine organoids, BPA did not significantly alter the expression of markers of stem cells (*LGR5*), enterocytes (*KRT20*, *ALPI*), goblet cells (*TFF3*), or Paneth cells (*LYZ1*) in our human model. The only exception was increased *ALPI* expression at 56 µM, a marker associated with intestinal injury and altered epithelial permeability [32], consistent with the reduced viability observed at this concentration.

PFOA has also been shown to affect murine intestinal organoids, inducing partial lysis and reducing budding and viability at concentrations up to 400 µM, although 100–300 µM had no significant effects [9]. Our findings extend these observations to human intestinal organoids, showing a non-monotonic response consistent with previous reports for PFOA [33] and our previous findings in bone spheroids [34]. Specifically, PFOA reduced organoid area at both pM and µM concentrations, without affecting viability, even at the highest concentration tested. This agrees with previous observations showing no effect of 100 µM PFOA on murine organoid viability [9]. Similarly to BPA, PFOA did not markedly alter organoid cellular composition, in agreement with previous findings in murine organoids, although these were limited to enterocyte and enteroendocrine cell markers [9]. Overall, both contaminants affected human intestinal organoid morphometry across a broad concentration range, with responses not necessarily proportional to exposure levels.

Interestingly, probiotic co-treatment showed a concentration-dependent protective effect, preventing the reduction in organoid area induced by BPA and PFOA at intermediate concentrations (56 pM BPA and 96 pM PFOA). This finding is particularly relevant considering the non-monotonic responses observed for these contaminants, which may involve different mechanisms predominating at different exposure levels, including receptor-mediated effects, feedback mechanisms, and changes in cellular responsiveness [10,35]. Accordingly, probiotic-mediated protection may depend on both contaminant concentration and the underlying cellular response. At higher concentrations, the toxic insult may exceed the protective capacity of the probiotic, whereas at lower concentrations, the mechanisms involved may be less susceptible to modulation. Probiotics have been reported to mitigate BPA toxicity through direct interaction with the contaminant and modulation of oxidative and cellular stress responses [22,23,36]. Similarly, lactic acid bacteria have been shown to attenuate PFOA-induced hepatic toxicity through contaminant adsorption and modulation of oxidative stress and intestinal responses [37], as well as intestinal toxicity induced by combined PFOA and PFOS exposure through modulation of oxidative stress and gut microbiota metabolism [38]. Our findings extend this evidence by demonstrating probiotic-mediated protection against BPA- and PFOA-induced alterations in human intestinal organoids, highlighting the potential of probiotics as a strategy to protect from the intestinal effects of environmental contaminant exposure.

Notably, combined exposure to BPA and PFOA at intermediate concentrations (56 pM and 96 pM, respectively) reduced human intestinal organoid area, an effect completely prevented by probiotic co-treatment. This represents a particularly relevant finding, as it provides the first evidence, to our knowledge, of probiotic-mediated protection against EDC-induced toxicity in human intestinal organoids, particularly under combined exposure conditions. Although previous studies have reported protective effects of probiotics against individual environmental contaminants, their potential to counteract the effects of contaminant mixtures in advanced human 3D models remains largely unexplored. Previous findings from our group also demonstrated adverse effects of combined BPA and PFOA exposure in human fetal osteoblast spheroids [34], further supporting the relevance of investigating contaminant mixtures in advanced 3D models. Overall, the ability of probiotic co-treatment to prevent the morphometric alterations induced by combined BPA and PFOA exposure represents the main novel finding of this study and strengthen the evidence for the potential application of probiotics as a protective strategy against EDC-induced intestinal toxicity.

The reduction in organoid area induced by individual and combined contaminant exposure may partly involve impaired epithelial proliferation. Indeed, BPA has been associated with cell-cycle arrest in colorectal cancer cells (HCT116 and HCT-8) [39] and reduced intestinal cell proliferation in mice [40], while PFOA reduces budding efficiency in murine intestinal organoids [9]. However, Ki-67 quantification in our study revealed only a slight reduction following individual or combined exposure, suggesting that impaired proliferation alone cannot fully explain the observed morphometric changes and that additional cellular processes may contribute.

Another potential mechanism underlying the intestinal detrimental effects of these contaminants is the induction of oxidative stress and alterations in membrane lipid homeostasis. Previous studies have shown that both BPA and PFOA can affect intestinal tissues through oxidative stress, lipid metabolism alterations, epithelial membrane damage, and disruption of tight-junction integrity [2,6,26,41]. BPA exposure has been associated with increased lipid peroxidation in intestinal enterocytes and increased intestinal permeability in mice [1,26]. Similarly, PFOA exposure has been associated with epithelial stress, altered lipid metabolism, oxidative stress, mitochondrial dysfunction, and changes in tight-junction proteins in intestinal models [6,7,41]. Although the effects of combined BPA and PFOA exposure on the intestinal barrier remain poorly characterized, previous studies indicate that contaminants co-exposure can exacerbate intestinal alterations. Microplastics, for instance, have been reported to enhance PFOA-associated tight-junction alterations, while BPA combined with diisobutyl phthalate has been associated with more pronounced mucosal damage and intestinal hyperpermeability [6,13,42]. Our results in human intestinal organoids are consistent with these observations and provide additional information on BPA and PFOA co-exposure. Both contaminants, alone or in combination, were associated with increased lipid peroxidation and lipid saturation, as detected by FTIRI analysis, thus possibly affecting membrane properties and cellular integrity. Interestingly, probiotics have been increasingly investigated for their ability to counteract intestinal damage induced by environmental contaminants, including EDCs. Their mitigating effects appear to involve the modulation of oxidative stress and lipid metabolism. Indeed, probiotic supplementation has been reported to reduce lipid peroxidation and oxidative stress, even in models of PFOA exposure, while *Lactobacillus* and *Bifidobacterium* strains can attenuate ROS production and lipid perturbations under metabolic or toxicant-induced stress [23,38,43,44]. In BPA-exposed models, probiotic supplementation has been shown to improve barrier integrity, restore short-chain fatty acids (SCFA) production, and reduce BPA accumulation, while *Lactococcus lactis* strains and their postbiotics can counteract BPA-induced barrier disruption [45,46]. Collectively, these observations support a potential role for probiotics in counteracting both oxidative/lipid disturbances and thus leading to the mitigation of epithelial barrier dysfunction induced by environmental contaminants. Notably, in our study, probiotic co-administration attenuated the alterations in lipid peroxidation and saturation, as also supported by PCA of the FTIRI data, in which contaminant-plus-probiotic groups showed a phenotype closer to that of the probiotic-only group.

Considering the effects reported for BPA and PFOA, alterations of oxidative homeostasis and cellular membrane integrity may also ultimately result in DNA damage which then activates DNA damage response pathways. Both contaminants have been associated with DNA strand breaks and apoptotic responses in intestinal models, with oxidative stress implicated as a key underlying mechanism [2,6,47,48]. PFOA exposure has likewise been associated with DNA damage and activation of DNA damage-response pathways, including alterations in *OGG1*, *TP53*, and γH2AX, although the available evidence suggests that its genotoxic effects are predominantly indirect and related to oxidative stress rather than direct interaction with DNA [49,50]. In contrast, BPA affects genomic integrity through both oxidative mechanisms and the formation of BPA-DNA adducts [51–53]. In particular, BPA-induced DNA adducts have been proposed to interfere with DNA replication, generating new ssDNA gaps in the nascent DNA strand that can be repaired or, if persistent, may contribute to the formation of DSBs [53]. Thus, BPA and PFOA may converge on DNA damage through partially overlapping but not necessarily identical mechanisms. Consistent with this evidence, both contaminants, alone and in combination, increased the number of TUNEL-positive cells in our human intestinal organoids model, indicating increased DNA fragmentation. Because TUNEL detects DNA strand breaks without discriminating between SSBs and DSBs, these results were interpreted alongside the levels of DNA damage-response proteins. Both BPA- and PFOA-exposed organoids showed increased PARP1 levels, activation of DNA damage-response pathways, particularly those engaged by SSBs. Therefore, the increased TUNEL positivity should not be accounted mainly to double-strand DNA break, rather than SSBs, since specific repairing system for DSBs is not activated. An important aspect of our results is the response to probiotic co-administration. Probiotics have been reported to exert antigenotoxic and cytoprotective effects through multiple mechanisms, including modulation of oxidative stress, sequestration or reduction of toxicant bioavailability, and preservation of intestinal barrier integrity [36,45,46,54]. In our organoid model, probiotic co-administration protected the organoid from the development of the TUNEL-positive phenotype induced by the contaminants, although the response differed according to the exposure condition. Following BPA exposure, probiotic treatment was associated with reduced TUNEL positivity compared to control and together with increased PARP1 levels and double strand DNA break repairing foci, suggesting that preservation or enhancement of DNA damage-response capacity by probiotic may contribute to the observed protection. This interpretation is also compatible with the previously described ability of probiotic strains to attenuate BPA-induced oxidative and epithelial damage [45,46].

In PFOA-exposed organoids, probiotic co-administration also reduced TUNEL positivity, but without the same increase in PARP1 and double strand DNA break repairing foci observed in the BPA-containing conditions. Given the predominantly indirect, oxidative nature proposed for PFOA-associated genotoxicity, the reduction in oxidative and lipid perturbations observed following probiotic treatment may have limited the upstream processes leading to DNA damage. Thus, in this context, the protective effect of probiotic may occur primarily through attenuation of the initial oxidative insult rather than through an evident increase in DNA repair-related responses. The response to combined BPA+PFOA exposure was characterized by a pattern of effects that appeared to encompass features observed under the individual contaminant conditions. Probiotic co-administration was associated with reduced TUNEL positivity and increased PARP1 levels, suggesting a response involving aspects of both the BPA- and PFOA-associated profiles. Considering the reported involvement of oxidative stress in BPA- and PFOA-associated DNA fragmentation, the antioxidant effects observed following probiotic treatment may be relevant to the reduced TUNEL positivity under BPA+PFOA+P condition. The pattern found in BPA+PFOA+P group may also reflect the contribution of the BPA-associated replication/repair pathway to the combined response. Other than increasing oxidative stress, BPA can also induce DNA adduct formation, which may give rise to replication-associated single-strand DNA breaks that can either be repaired or, if persistent, progress to double-strand breaks [53].In this context, the increased PARP1 level observed in the BPA+PFOA+P group may be consistent with a cellular response to DNA lesions arising through these potentially distinct mechanisms, although the present data do not allow us to determine their relative contributions. However, this interpretation remains mechanistic and cannot establish that PARP1 activation prevented DSB formation in our model. Interestingly, the response of the combined exposure did not appear to exceed that observed for the individual contaminants and, following probiotic treatment, showed intermediate features between the BPA- and PFOA-associated responses. This finding may indicate that the two contaminants interact at the level of the cellular response to genotoxic stress; however, the present data are insufficient to establish a formal antagonistic interaction. Overall, our findings suggest that probiotic co-administration can attenuate contaminant-associated DNA damage in human intestinal organoids, potentially through both reduction of upstream oxidative stress and modulation of DNA damage-response pathways, with the relative contribution of these mechanisms depending on the contaminant and exposure condition.

## 5. Conclusions

Overall, this study provides evidence that BPA and PFOA, both individually and in combination, adversely affect human intestinal organoid homeostasis through alterations in epithelial morphology, lipid composition and DNA integrity. Importantly, the absence of consistent changes in Ki-67 levels suggest that impaired proliferation is unlikely to be the main determinant of the observed reduction in organoids area. Instead, the concomitant alterations in lipid homeostasis and peroxidation and DNA damage point to a multifactorial cellular response. Probiotic co-administration attenuated several of these effects, including the morphometry and DNA-damage phenotypes and contaminant-associated lipid alterations, although the extent of protection differed according to the contaminant. This study reports the first evidence of the protective capacity of probiotics against the combined exposure to BPA and PFOA in a human intestinal 3D model. Collectively, these findings support the use of human intestinal organoids as a relevant experimental platform for studying realistic, combined exposures to environmental contaminants and further confirm that probiotic interventions may represent a promising strategy to counteract selected aspects of contaminant-induced intestinal toxicity. These findings provide valuable information for regulatory agencies regarding the potential human toxicity of plasticizers and PFAS, particularly in the context of non-monotonic dose–response relationships and co-exposure. Further studies are needed to elucidate in greater depth the molecular mechanisms underlying these effects.

## Declarations

### Ethics approval and consent to participate

Human intestinal biopsies were obtained from the Bellvitge University Hospital in accordance with the ethical committee of the Bellvitge University Hospital, protocol number PR368/20.

## Consent for publication

Not applicable

## Availability of data and materials

The dataset used and/or analyzed during the current study are available from the corresponding author on reasonable request.

## Author’s contribution

Conceptualization: O.C., C.G., M.L., J.G.; Visualization: M.L., C.G.; Validation: C.G., M.L., C.S., E.G.; Software: C.G., M.L., C.S., E.G.; Methodology: C.G., M.L., C.S., E.G., J.T., M.D.; Investigation: C.G., M.L., C.S., E.G., M.D.; Formal analysis: C.G., M.L., C.S., E.G., M.D.; Data curation: C.G., M.L., C.S., E.G., M.D.; Writing – original draft: C.G., M.L., O.C.; Writing – review & editing: C.G., M.L., C.S., E.G., J.G., O.C.; Supervision: O.C., J.G.; Resources: O.C., J.G.; Project administration: O.C., J.G.; Funding acquisition: O.C., J.G. All authors have read and approved the manuscript.

## Acknowledgements

Not Applicable

