## Supporting Information for "Exposure to BPA and/or PFOA disrupts human intestinal organoid homeostasis: focus on the protective capacity of a probiotic formulation"

### Supplementary Materials and Methods

#### Human Intestinal Organoids Exposure to BPA and PFOA

After seeding, organoids were left forming for one day at 37 °C in 5% of $CO_2$ and then exposed to different concentrations of BPA (98 % analytical purity, Sigma-Aldrich, Milan, Italy) or PFOA (95%, analytical purity, Sigma-Aldrich, Milan, Italy) dissolved in DMSO for 3 days as follow: untreated control group (NTC); untreated control group + vehicle (DMSO 0.02%) (0.02% DMSO); 0.56 pM of BPA (EFSA tolerable daily intake concentration [1]; 56 pM of BPA (dietary exposure to BPA estimation [2]; 0.56 nM of BPA; 56 nM of BPA; 0.56 µM of BPA; 56 µM of BPA; 0.96 pM of PFOA (EFSA tolerable weekly intake concentration); 96 pM of PFOA (dietary exposure to PFOA estimation [3]); 0.96 nM of PFOA; 96 nM of PFOA; 0.96 µM of PFOA; 96 µM of PFOA. The experiment was conducted on three different organoid lines obtained from three different patients. Samples were microphotographed at day 4 after seeding using a ZEISS Axio Observer microscope at 5 X magnification mounted in an incubator chamber at 37 °C and 5% of $CO_2$ for the measurement of organoids area which were computed using Fiji ImageJ Software. At the end of the exposure, organoids were collected using 10% BSA in PBS and then washed three times to remove Matrigel. After washing, organoids were centrifuged (3 min at 500 x g at 4°C) and supernatant was discarded while the pellet containing organoids was frozen in dry ice and then stored at -80°C until further processed for RT-qPCR.

#### Administration of Graded Probiotic Concentrations to Human Intestinal Organoids

The commercial multi-strain probiotic SLAB51 (SivoMixx®, Ormendes SA, Jouxtens-Mézery, CH, Switzerland) contains eight lyophilized bacteria strains: *Streptococcus thermophilus* DSM 32245 (80 billion CFU); *B. lactis* DSM 32246 (25 billion CFU); *B. lactis* DSM 32247 (25 billion CFU); *L. acidophilus* DSM 32241 (5 billion CFU); *L. helveticus* DSM 32242 (1 billion CFU); *L. paracasei* DSM 32243 (12 billion CFU); *L. plantarum* DSM 32244 (16 billion CFU); *L. brevis* DSM 27961 (36 billion CFU), at a total concentration of $2 \times 10^{11}$ CFU/g. During organoid seeding, probiotic was administered through Matrigel by mixing organoids with lyophilized probiotic resuspended in 3 µL ultra-pure water as vehicle or by adding the same volume of probiotic resuspended probiotic in the medium. The treatment lasted 4 days and was set up as follows: untreated control group + 3 µL ultra-pure water during the seeding or in the medium (CTRL); $10^2$, $10^3$, $10^4$, $10^5$, $10^6$, $10^7$ CFU of probiotic. The experiment was conducted on three different organoid lines obtained from three different patients. In order to not reduce bacteria vitality, the penicillin/streptomycin supplementation of the medium was avoided. Samples were microphotographed at day 4 after seeding using a ZEISS Axio Observer microscope at 5 X magnification mounted in an incubator chamber at 37 °C and 5% of $CO_2$ for the measurement of organoids area that were computed using Fiji ImageJ Software.

A preliminary study was conducted for the probiotic concentration selection by administering $10^6$ CFU of probiotic through both Matrigel and medium using the same volume of vehicle (ultra-pure water) used above. The treatment lasted 4 days. The experiment was conducted on organoids derived from one patient as proof-of-concept for subsequent experiments. In order to not reduce bacteria vitality, the penicillin/streptomycin supplementation of the medium was avoided in all experiments involving probiotic administration. Samples were microphotographed at day 4 after seeding using a ZEISS Axio Observer microscope at 5 X magnification mounted in an incubator chamber at 37 °C and 5% of $CO_2$ for the measurement of organoids area which were computed using Fiji ImageJ Software.

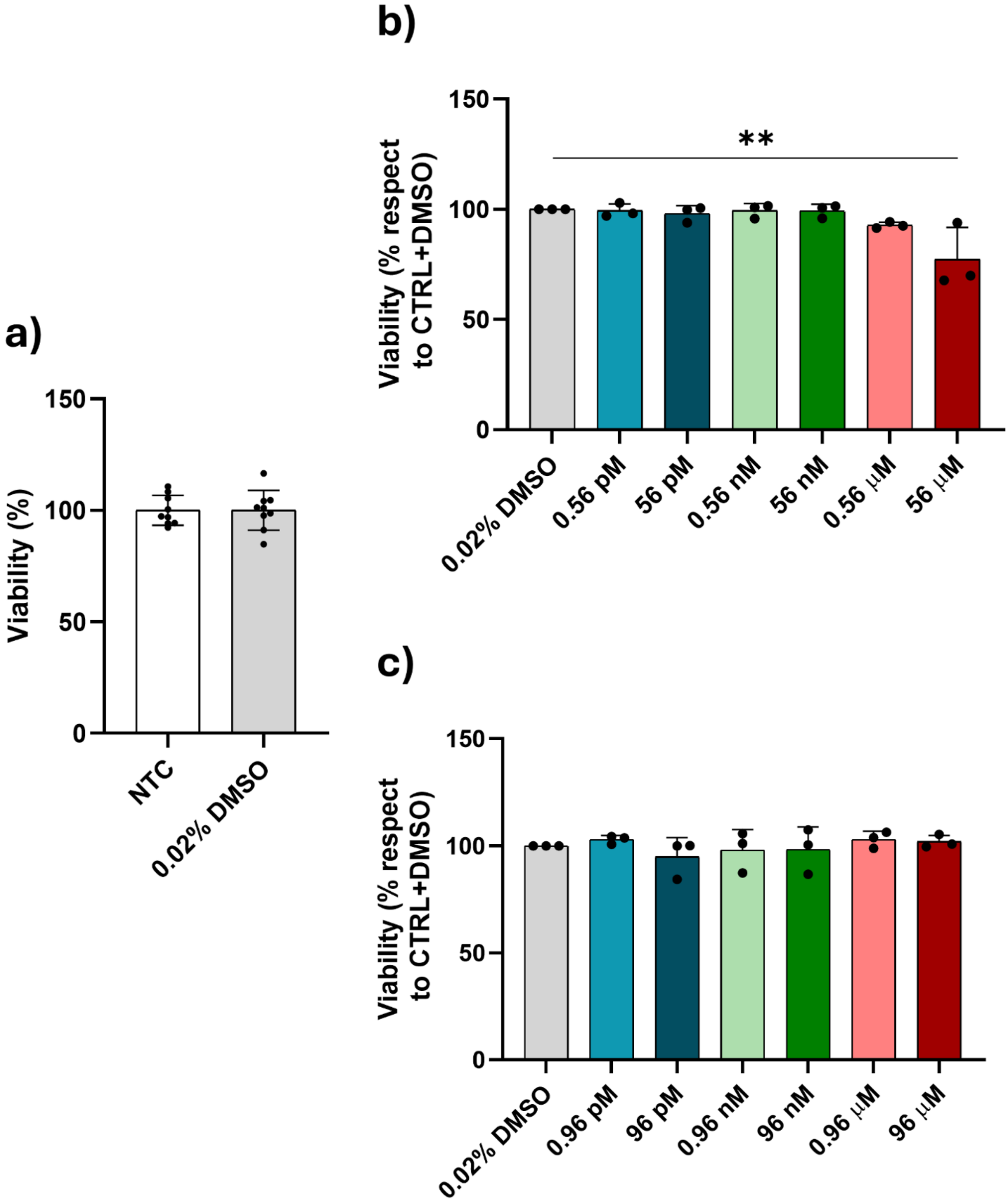


**Supplementary Figure 1.** Viability of human intestinal organoids. Cell viability was assessed using the PrestoBlue assay with fluorescence measured at 560 nm. Human intestinal organoids were analyzed under the following conditions: (a) untreated control (NTC) and vehicle control (0.02% DMSO) (b) BPA-exposed groups and (c) PFOA-exposed groups relative to CTRL. Data are presented as mean ± standard deviation (SD), with $n = 9$ per group. Statistical significance is denoted by asterisks (**, $p < 0.01$).

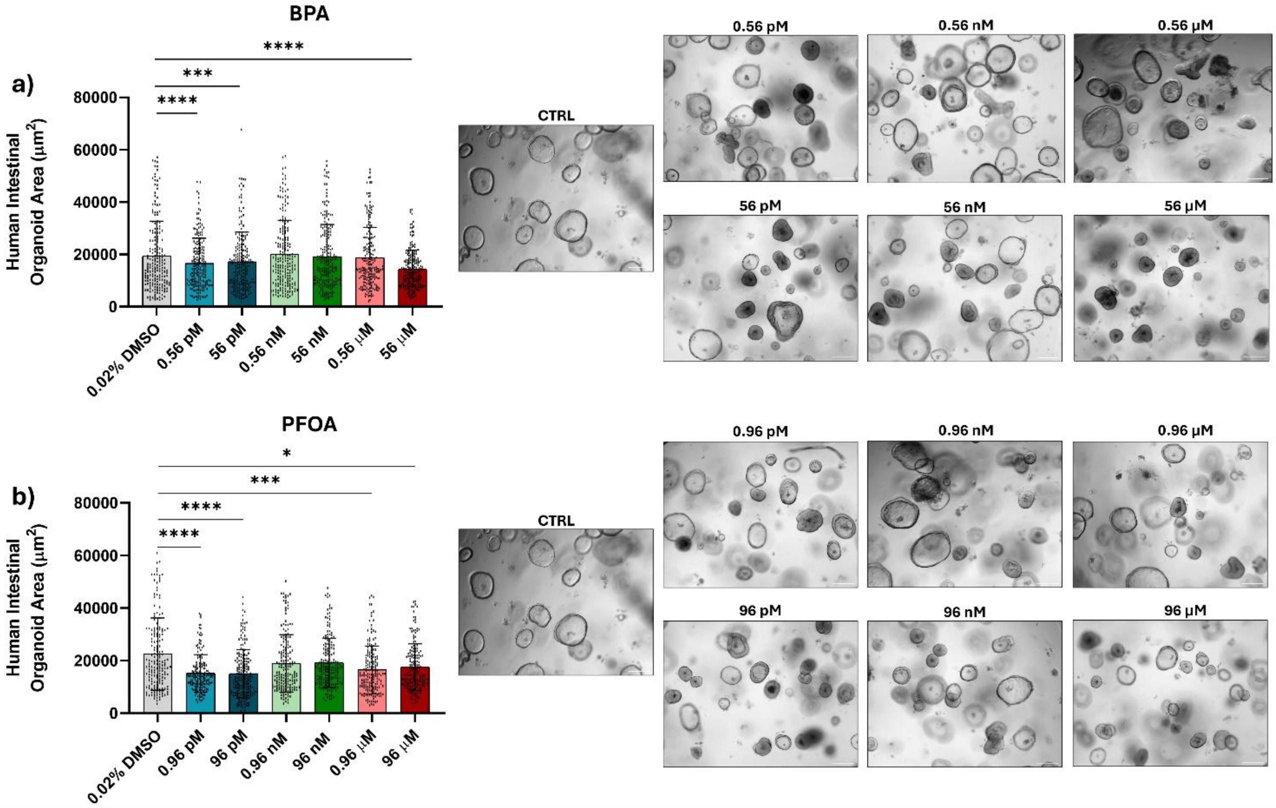


**Supplementary Figure 2.** Morphometric analysis of human intestinal organoids. Organoid area was quantified to assess morphological changes following exposure to (a) BPA and (b) PFOA, each compared to vehicle control (0.02% DMSO) for each experimet. Data are presented as mean ± standard deviation (SD), with $n = 200$ organoids per group. Statistical significance is indicated by asterisks (*, $p < 0.05$; **, $p < 0.01$; ****, $p < 0.0001$). Representative micrographs for each experimental condition are shown; scale bar = 200 μm.

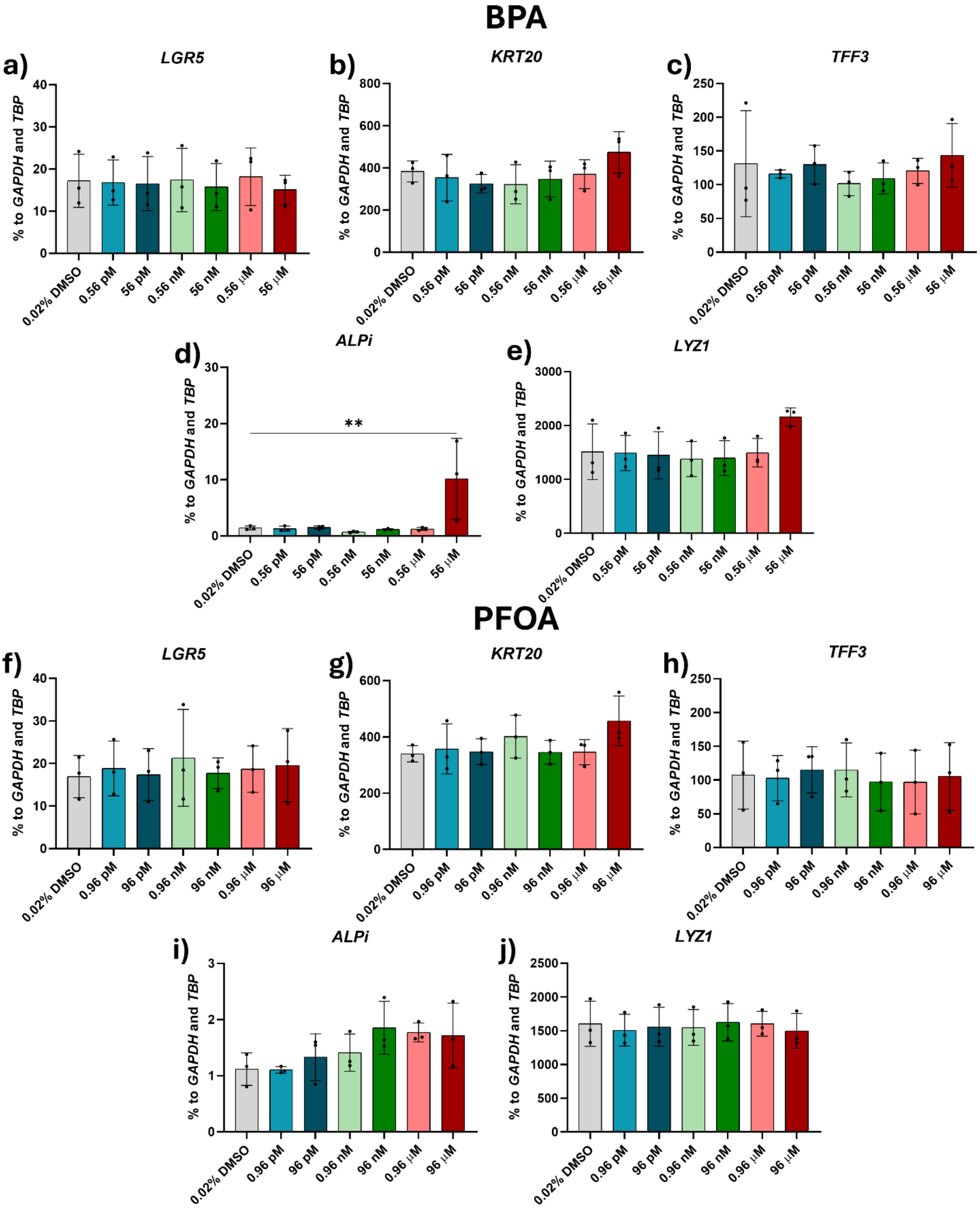



**Supplementary Figure 3.** Transcript analysis of intestinal epithelial cell lineage markers. Gene expression of markers representative of distinct intestinal epithelial cell lineages was assessed by RT–qPCR in (a–e) BPA-exposed groups and (f–j) PFOA-exposed groups. Expression levels were normalized to the housekeeping genes *GAPDH* and *TBP*. Data are presented as mean ± standard deviation (SD), with $n = 3$ per experimental group.

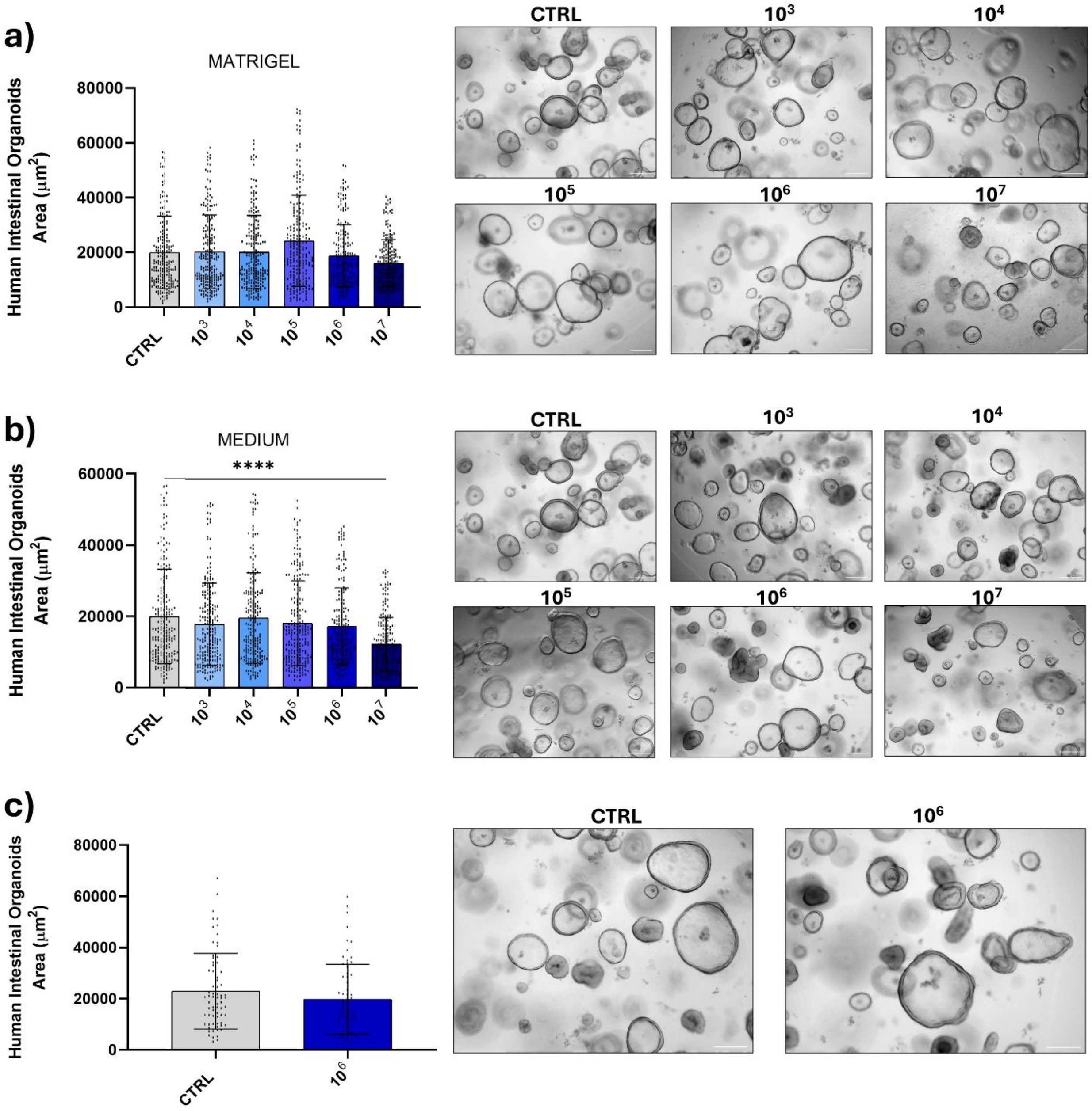



**Supplementary Figure 4. Morphometric analysis of human intestinal organoids following SLAB51 treatment.** Organoid area was quantified to evaluate morphological changes in (a) SLAB51-treated groups in Matrigel, (b) SLAB51-treated groups in medium, and (c) $10^6$ CFU of SLAB51-treated groups in both Matrigel and medium, each compared to untreated controls (CTRL). Data are presented as mean ± standard deviation (SD), with $n = 200$ organoids per group. Statistical significance is indicated by asterisks (****, $p < 0.0001$). Representative micrographs for each experimental condition are shown; scale bar = 200 µm.
